# Selective *APOE* ε4-associated remodeling of cell-type-specific VEGF transcriptional networks in Alzheimer’s disease

**DOI:** 10.64898/2026.11.30.769734

**Authors:** Yiyang Wu, Kyle J. Travaglini, Vilas Menon, Mariano Gabitto, Catherine C. Kaczorowski, Philip L. De Jager, C. Dirk Keene, Julie A. Schneider, David A. Bennett, Logan Dumitrescu, Timothy J Hohman

**Author notes:** Correspondence to: Yiyang Wu 3319 West End Ave., Suite 800, Nashville, TN 37203.

## Abstract

Vascular endothelial growth factor (VEGF) signaling contributes to neurovascular function and neuroinflammation in Alzheimer’s disease (AD), but how *APOE* ε4 and sex influence cell-type-specific VEGF transcriptional programs remains unclear. Analyzing 2.6 million single-nucleus transcriptomes from 613 ROS/MAP donors across 24 cortical cell subclasses, we found that most associations between VEGF-family genes and AD endophenotypes were robust to *APOE* ε4 adjustment, while two distinct cell-specific regulation patterns emerged. First, microglial *FLT1* showed the strongest *APOE* ε4-associated elevation irrespective of AD neuropathology and was positively associated with amyloid-β burden regardless of genotype. Although *FLT1* was concentrated in a minor microglial state, both associations spanned the major states. Its predicted regulator, the microglial *PPARG*(+) regulon, was also elevated in carriers, largely mediated by neuropathology. Second, excitatory neuronal *SP3*(+) activity (predicted target *NRP1*) was likewise elevated in carriers but showed a strong association independent of neuropathology. Sex showed limited evidence of effect modification. Together, these findings confirm robust associations between multiple VEGF family members and AD, while identifying pathology-linked and genotype-associated routes by which *APOE* ε4 engages VEGF signaling across neurons and microglia.

## Introduction

Beyond the hallmark accumulation of amyloid-β plaques (Aβ) and tau neurofibrillary tangles (tau), neurovascular dysfunction is increasingly recognized as an important component of Alzheimer’s disease (AD) pathophysiology, involving blood-brain barrier (BBB) disruption, impaired cerebrovascular reactivity, dysregulated angiogenic signaling, and interactions with chronic neuroinflammation^1^. Vascular endothelial growth factor (VEGF) signaling is a central mediator of these neurovascular processes. The VEGF signaling pathway comprises five ligands (encoded by *VEGFA*, *VEGFB*, *VEGFC*, *VEGFD*, and *PGF*), three receptors (encoded by *FLT1*, *KDR*, and *FLT4*), and two co-receptors (encoded by *NRP1* and *NRP2*; **Figure 1A**), which collectively regulate angiogenesis, vascular permeability, neuronal survival, and immune responses within the neurovascular unit^2,3^. Altered VEGF-family gene expression has been associated with AD neuropathological burden, cognitive decline, and neurovascular injury in multiple human cohorts^4–7^.

**Figure 1.**
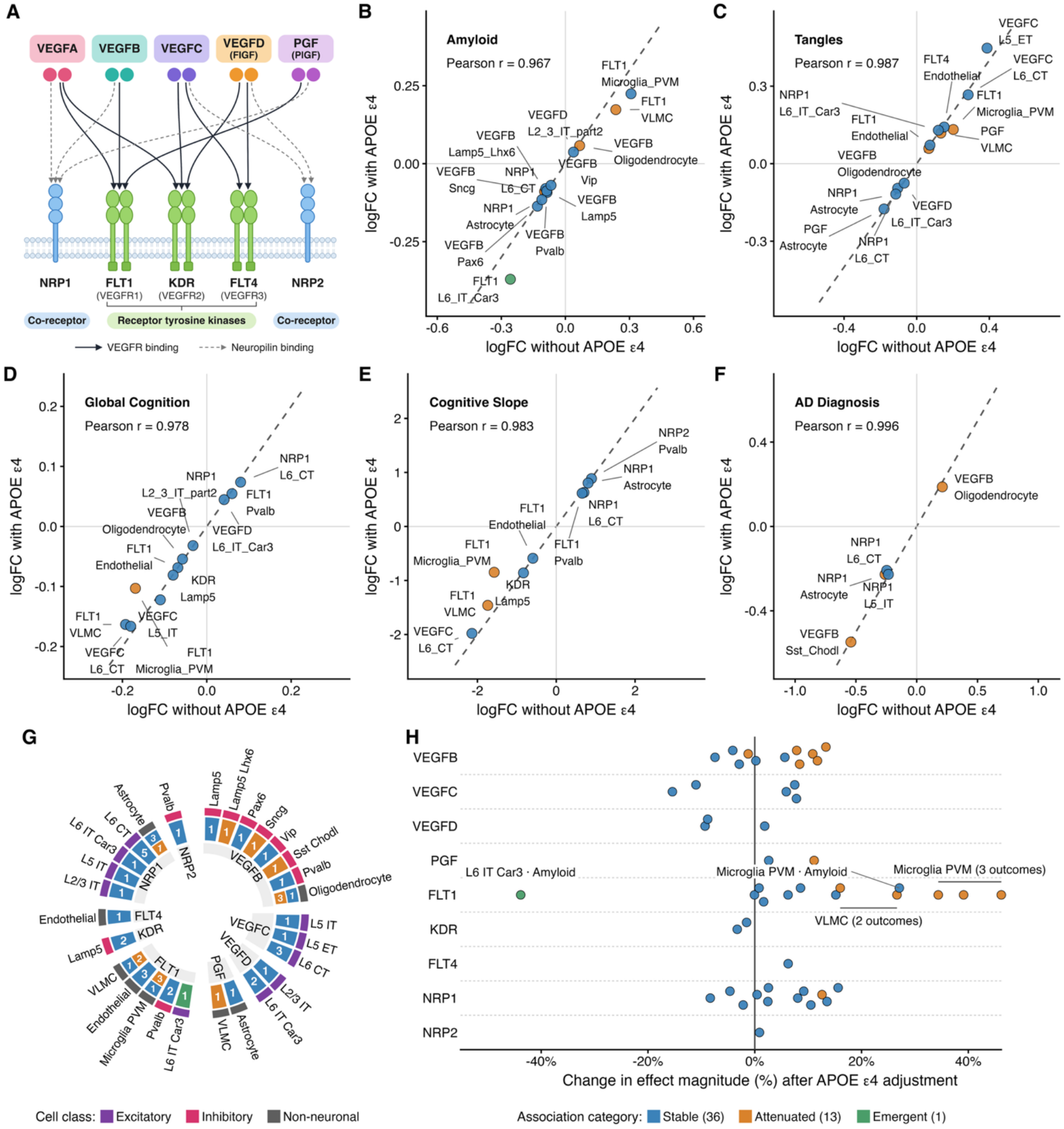
VEGF-family interactions and the influence of *APOE* ε4 adjustment on VEGF–AD associations. **(A)** Schematic of the ten VEGF-family genes analyzed. The ligands *VEGFA*, *VEGFB*, *VEGFC*, *VEGFD* and *PGF* bind the receptor tyrosine kinases *FLT1* (VEGFR1), *KDR* (VEGFR2) and *FLT4* (VEGFR3) (solid arrows), and the neuropilins *NRP1* and *NRP2* act as co-receptors (dashed arrows). Only the main binding partners are shown; VEGF-C and VEGF-D bind VEGFR2 after proteolytic processing. **(B–F)** Scatterplots comparing effect estimates (logFC) from NEBULA negative binomial mixed models before (x-axis) and after (y-axis) inclusion of *APOE* ε4 carrier status as a covariate for five AD endophenotypes: (B) amyloid, (C) tangles, (D) last global cognition, (E) longitudinal cognitive slope and (F) AD diagnosis with pathology confirmation. Each point represents a VEGF-family gene–cell subclass association reaching FDR significance in either model (n = 50); one association (*NRP1* in L4 IT neurons with last global cognition) that did not pass quality control in the adjusted model is not shown. The dashed diagonal denotes identical effect estimates before and after *APOE* ε4 adjustment. Labels indicate the corresponding VEGF-family gene and transcriptomic subclass. Associations were classified as “Stable” (blue) if significant in both models, “Attenuated” (orange) if significant only before *APOE* ε4 adjustment, or “Emergent” (green) if significant only after adjustment; the key gives the number of associations in each category across all five endophenotypes. Pearson correlation coefficients (r) summarize concordance between effect estimates from the two models for each endophenotype. **(G)** Circular summary of the same 50 associations across 28 gene–cell subclass pairs. Each sector is a VEGF-family gene (ligands, then receptors; *VEGFA* had no FDR-significant association and is not shown), and each square within it is a cell subclass with at least one significant association for that gene; the outer band indicates cell class (excitatory, purple; inhibitory, pink; non-neuronal, grey). Squares are colored by category, and the number in each square gives how many of the five endophenotypes fall in that category. Squares divided into two colors (n = 4) mark gene–subclass pairs with associations in more than one category. **(H)** Change in effect magnitude after *APOE* ε4 adjustment, calculated as 100 × (1 − |logFC_adj_| / |logFC_unadj_|), for each of the 50 associations, grouped by gene (alternating bands). Colors denote association category as in (B–G). Brackets mark the *FLT1* associations in Microglia PVM and VLMCs that lost significance after adjustment. FDR, false discovery rate (Benjamini–Hochberg); logFC, log fold change.

We previously identified associations between expression of the VEGF gene family from brain tissue and AD endophenotypes across ROS/MAP cohorts. In bulk dorsolateral prefrontal cortex (DLPFC) tissue, higher expression of *VEGFB*, *FLT1*, *PGF*, and *FLT4* was associated with accelerated cognitive decline and greater AD neuropathological burden^5,6^. More recently, using single-nucleus RNA sequencing (snRNA-seq) data from 424 ROS/MAP donors, we demonstrated that VEGF-family genes exhibit cell-type-specific associations with AD endophenotypes^8^. Higher microglial *FLT1* and endothelial *FLT4* expression were associated with greater neuropathological burden and poorer cognitive outcomes, whereas higher astrocyte *NRP1* expression was associated with more favorable cognitive trajectories. These findings established a cell-type-resolved VEGF–AD transcriptional landscape but did not examine the potential influence of *APOE* genotype or sex.

The apolipoprotein E ε4 (*APOE* ε4) allele is the strongest common genetic risk factor for late-onset AD and has profound effects on neurovascular and immune function^9,10^. *APOE* ε4 promotes BBB disruption, impairs pericyte integrity, alters endothelial signaling, and accelerates neurovascular unit dysfunction independent of Aβ and tau pathology^11,12^. In parallel, *APOE* ε4 reprograms microglial transcriptional states toward inflammatory and disease-associated phenotypes characterized by altered lipid metabolism, immune activation, and cellular stress responses^13,14^. Several of these processes intersect directly with VEGF signaling pathways; *FLT1* (encoding VEGFR1) regulates microglial migration and inflammatory activation^15^, and VEGF receptor signaling contributes to endothelial barrier integrity and vascular remodeling^2,16^. Despite these mechanistic connections, it remains unknown whether *APOE* ε4 modifies VEGF gene expression programs or VEGF-associated transcriptional regulatory networks within specific brain cell populations. Our previous bulk RNA-seq analyses of the prefrontal cortex identified interactions between *APOE* ε4 and both *NRP1* and *VEGFA* expression on late-life cognition decline^17^. Studies have established that female *APOE* ε4 carriers exhibit greater AD susceptibility and neuropathological burden than male carriers, potentially reflecting sex-dependent interactions between vascular dysfunction, immune responses, and tau pathology^18,19^. Emerging evidence also suggests sex-dependent regulation of VEGF signaling in brain aging and AD. Circulating VEGF-family proteins exhibit sex- and age-dependent associations with cognition and brain atrophy^20^, while cerebrovascular transcriptomic studies have identified sex-specific alterations in VEGFA-related signaling and angiogenic pathways in AD^21^. Whether sex modifies *APOE* ε4-associated VEGF transcriptional programs in specific human brain cell populations remains largely unexplored.

In the present study, we investigated *APOE* ε4-associated alterations in VEGF signaling using snRNA-seq data from 613 ROS/MAP participants comprising 2.6 million nuclei across 24 transcriptionally defined cell subclasses. We combined negative binomial mixed-model analyses of ten VEGF-family genes with regulon activity quantification using pySCENIC. Specifically, we evaluated *APOE* ε4-associated differential expression, *APOE* ε4-dependent modulation of VEGF-endophenotype relationships, genotype-stratified associations with AD pathology and cognition, and sex-dependent effects. By integrating gene-level and regulatory-network analyses, we sought to determine whether *APOE* ε4 reshapes VEGF-associated transcriptional programs in a cell-type-specific manner and to identify molecular mechanisms linking *APOE* genotype, AD endophenotype, and neurovascular dysfunction.

## Results

### Cohort characteristics

613 ROS/MAP donors from the IAC study (syn64410371) were included in this project, excluding individuals with missing data for any analyzed AD endophenotype or *APOE* ε4 genotype information, or who had a PMI exceeding 48 hours. The cohort was 62.8% female (n = 385), with a mean age at death of 88.5 years, 17.6 years of education, and a mean PMI of 7.6 hours. *APOE* ε4 carriers accounted for 25.4% (n = 156) of the cohort. Among the 247 participants with complete Braak, CERAD, and clinical cognitive diagnostic data, 189 (76.5%) were pathology-positive AD dementia cases, and 58 were pathology-free cognitively normal controls. Across the entire cohort, the distribution of clinical cognitive diagnoses was 34.9% cognitively normal, 24.3% MCI, and 40.8% AD or other dementias. Compared to non-carriers, *APOE* ε4 carriers demonstrated significantly greater Aβ load (amyloid) and PHF tau tangle density (tangles), worse cognitive performance (both longitudinal slope and last visit score), and a higher prevalence of AD or other dementias (**Table 1**).

**Table 1.** Characteristics of ROS/MAP donors included in the study.

|  |  | ***APOE* ε4 status** |  |  |
| **Characteristic** | **All**<br>(n = 613) | **Carriers**<br>(n = 156) | **Non-carriers**<br>(n = 457) | ***P* value** |
|---|---|---|---|---|
| **Demographics** |  |  |  |  |
| Age at death, years | 88.50 ± 6.61 | 87.87 ± 5.99 | 88.71 ± 6.80 | 0.147 |
| Education, years | 16.60 ± 3.52 | 16.88 ± 3.37 | 16.50 ± 3.56 | 0.236 |
| Female, n (%) | 385 (62.8) | 97 (62.2) | 288 (63.0) | 0.927 |
| **Tissue** |  |  |  |  |
| Postmortem interval, hours | 7.64 ± 4.93 | 7.17 ± 4.37 | 7.81 ± 5.11 | 0.131 |
| **Neuropathology** |  |  |  |  |
| Aβ load | 1.04 ± 0.79 | 1.46 ± 0.68 | 0.90 ± 0.78 | <0.001 |
| PHF tau tangle density | 1.26 ± 0.89 | 1.67 ± 1.09 | 1.12 ± 0.76 | <0.001 |
| **Cognition** |  |  |  |  |
| Last global cognition | −0.92 ± 1.20 | −1.39 ± 1.34 | −0.76 ± 1.10 | <0.001 |
| Cognitive slope | −0.13 ± 0.10 | −0.17 ± 0.12 | −0.11 ± 0.10 | <0.001 |
| **Clinical diagnosis at death, n (%)** |  |  |  |  |
| MCI | 149 (24.3) | 27 (17.3) | 122 (26.7) | <0.001 |
| AD or other dementia | 250 (40.8) | 93 (59.6) | 157 (34.4) | <0.001 |

Values are mean ± standard deviation or n (%). *APOE* ε4 carriers carry at least one ε4 allele.
AD, Alzheimer’s disease; *APOE*, apolipoprotein E; Aβ, amyloid-β; MCI, mild cognitive impairment; PHF, paired helical filament; ROS/MAP, Religious Orders Study and Rush Memory and Aging Project.

### *APOE* ε4 influences a subset of VEGF–AD associations

To determine whether VEGF–AD associations were robust to *APOE* ε4 status, we repeated the previously published gene-level association analyses^8^ in the expanded cohort with *APOE* ε4 carrier status as an additional covariate, and compared the results with an otherwise identical model fitted to the same donors without this adjustment (**Figure 1B–F**). The adjusted model identified 37 FDR-significant associations across the ten VEGF–family genes, spanning multiple cell subclasses and AD endophenotypes (**Supplementary Table S1**), and the unadjusted model identified 50 (**Supplementary Table S2**). One unadjusted association, *NRP1* in L4 IT neurons with last global cognition, did not pass quality control in the adjusted model and was excluded from the comparison.

Of the remaining associations, 50 were significant in at least one model: 36 (72%) in both (stable), 13 (26%) only without adjustment (attenuated) and one only with adjustment (emergent). Effect estimates were highly concordant between models (Pearson r = 0.97–1.00 across outcomes), and no direction reversals among attenuated associations. Stable associations included prominent previously reported signals involving microglial *FLT1* with amyloid, *VEGFB* in multiple inhibitory neuronal subclasses, *VEGFC* in excitatory neurons, and *NRP1* in L6 CT neurons. For *NRP1* in L6 CT neurons, higher expression remained associated with lower neuropathologic burden and better cognitive outcomes, and expression remained lower in individuals with clinicopathologic AD.

The 13 attenuated associations were concentrated in *FLT1* (five associations) and *VEGFB* (six associations) but arose through distinct statistical patterns (**Figure 1G-H**). All five attenuated *FLT1* associations occurred in Microglia PVM (tangles, last cognition and cognitive slope) or VLMCs (amyloid and cognitive slope). Adjustment reduced the magnitude of these estimates by 16–27% in VLMCs and 34–46% in Microglia PVM. By contrast, the stable microglial *FLT1*–Aβ association attenuated by 27%, whereas the median absolute change among all other stable associations was only 5.9%. These reductions indicate greater sensitivity of *FLT1*–AD associations to genotype adjustment in these two subclasses. In contrast, the six attenuated *VEGFB* associations, involving Lamp5 Lhx6, Sncg, and Sst Chodl interneurons and oligodendrocytes, showed coefficient changes of no more than 13%. Despite these relatively small changes, the associations no longer met the FDR threshold (P_FDR_ = 0.053–0.14). The remaining two attenuated associations, involving astrocytic *NRP1* with clinicopathologic AD diagnosis and VLMC *PGF* with tangles, showed similarly modest coefficient changes (11–13%). The single emergent association, a negative association between *FLT1* expression in L6 IT Car3 neurons and amyloid, reached significance only after *APOE* ε4 adjustment.

We then fitted genotype × endophenotype interaction models to test whether these associations differ between carriers and non-carriers. No gene-subclass-endophenotype interaction survived FDR correction (**Supplementary Table S3**), indicating that *APOE* ε4 status does not detectably alter how VEGF-family expression tracks with neuropathology or cognition. Consistent with this lack of significant interaction, exploratory *APOE* ε4-stratified analyses yielded a small number of significant associations (seven total; **Figure 2A**; **Supplementary Table S4**): In non-carriers, higher *NRP1* expression in L6 CT neurons tracked with lower paired helical filament (PHF) tau tangle burden (logFC = –0.103, P_FDR_ = 0.011), slower cognitive decline (logFC = 0.686, P_FDR_ = 0.023), and better last global cognition (logFC = 0.083, P_FDR_ = 6.59 × 10^−5^); higher endothelial *FLT4* expression was associated with greater tangles (logFC = 0.204, P_FDR_ = 0.012), extending the previously reported endothelial *FLT4*-amyloid association to tangles;^8^ and *VEGFB* in Pax6 and Pvalb inhibitory neurons was associated with lower amyloid (logFC = –0.149 , P_FDR_ = 0.047 and logFC = –0.107, P_FDR_ = 0.017 respectively), consistent with our previous observations.^8^ In carriers, *VEGFD* in L6 IT Car3 neurons was associated with lower amyloid (logFC = –0.152, P_FDR_ = 0.027); however, because this signal was not supported by a significant interaction and failed to reach significance in the full cohort, it should be interpreted as exploratory. Lastly, we tested whether sex modified these relationships by fitting a three-way sex × *APOE* ε4 × endophenotype interaction model alongside stratified *APOE* ε4 × endophenotype models in female and male donors separately (**Supplementary Tables S5 and S6**). Although a single three-way interaction reached FDR significance (*FLT1* in L2/3 IT excitatory neurons with cognitive slope; logFC = 5.0, P_FDR_ = 0.03), this signal lacked support from corresponding two-way interactions within either sex. Consequently, evidence for sex-dependent modification remains restricted to an isolated finding rather than reflecting a systematic biological pattern across the VEGF-family genes.

**Figure 2.**
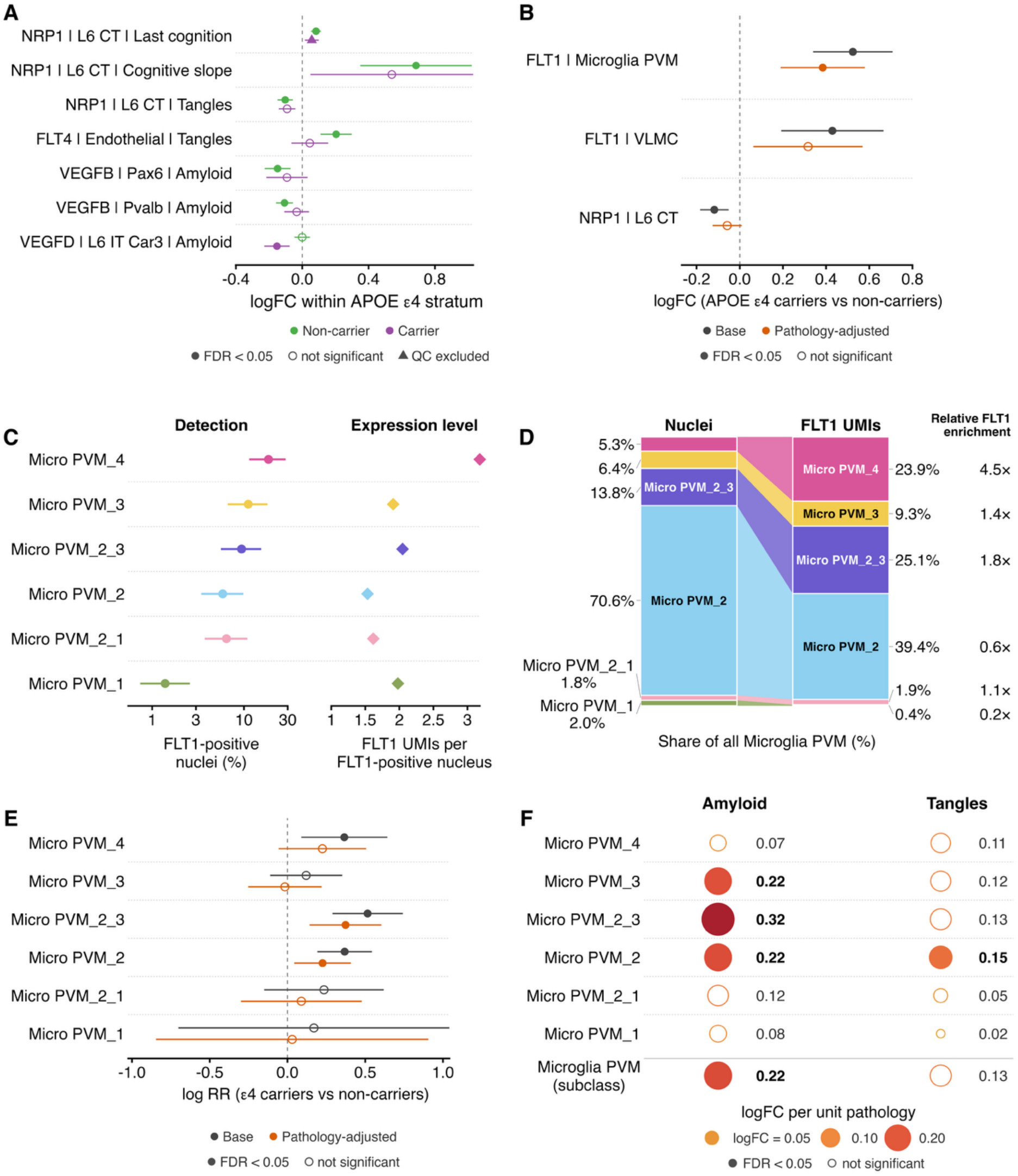
*APOE* ε4-associated VEGF expression differences and *FLT1* heterogeneity across microglial states. **(A)** *APOE* ε4-stratified associations between VEGF-family gene expression and AD endophenotypes for all gene–subclass–outcome combinations reaching FDR significance in either the carrier or the non-carrier analysis. Estimates are shown for non-carriers (green) and carriers (purple) where available. Points denote effect estimates and horizontal lines 95% confidence intervals. The triangle denotes the exploratory *APOE* ε4-carrier *NRP1*–L6 CT–last cognition estimate, which did not meet the predefined model convergence criterion and was excluded from FDR correction. **(B)** VEGF-family gene–subclass associations with *APOE* ε4 carrier status that were significant after FDR correction in the base model, shown with the corresponding estimates after additional adjustment for amyloid and tangles. Effect estimates are logFC comparing *APOE* ε4 carriers with non-carriers. For each gene–subclass pair, the upper estimate (grey) is from the base model and the lower estimate (orange) from the pathology-adjusted model, both fitted to donors with amyloid and tangle measurements. Points denote effect estimates and horizontal lines 95% confidence intervals. **(C)** *FLT1* detection and expression level by microglial supertype. Detection (left; log scale) is the percentage of nuclei with at least one *FLT1* UMI, from a binomial mixed model. Expression level (right) is the number of *FLT1* UMIs per *FLT1*-positive nucleus, from a negative binomial mixed model of the *FLT1* UMIs beyond the first in each positive nucleus, with the number of *FLT1*-positive nuclei as offset. Estimates are for a typical donor at average sequencing depth and the reference 10× method. Points denote estimates and horizontal lines 95% confidence intervals. **(D)** Composition of Microglia PVM nuclei and *FLT1* UMIs by supertype. Stacked bars show each supertype’s share of all Microglia PVM nuclei (left) and of all Microglia PVM *FLT1* UMIs (right), pooled across donors; bands connect the two shares of each supertype. Relative *FLT1* enrichment is the share of *FLT1* UMIs divided by the share of nuclei; values above 1 indicate more *FLT1* than expected from the supertype’s size. Monocytes (∼0.1% of nuclei) are not shown. **(E)** *APOE* ε4 carrier versus non-carrier log rate ratios for *FLT1* abundance (*FLT1* UMIs per 10,000 UMIs) within each microglial supertype, from the base model (grey; adjusted for age at death, sex, post-mortem interval and 10× method) and the pathology-adjusted model (orange; additionally adjusted for amyloid and tangles), fitted to the same donors. Points denote estimates and horizontal lines 95% confidence intervals. **(F)** *FLT1* associations with amyloid and tangles within each microglial supertype and in the whole Microglia PVM subclass, from *APOE* ε4-adjusted NEBULA main-effect models. Values give logFC per unit of the square-root-transformed pathology measure; Circle area is proportional to logFC, and color darkens with increasing logFC. Filled circles indicate *P*_FDR_ < 0.05 and open circles non-significant associations (supertypes: FDR across supertypes and both outcomes; subclass: FDR from the main analysis). FDR, false discovery rate (Benjamini–Hochberg); logFC, log fold change; PVM, perivascular macrophage; RR, rate ratio; UMI, unique molecular identifier.

### Cell-type-selective VEGF expression changes in *APOE* ε4 carriers

We next examined whether *APOE* ε4 carrier status was associated with differential expression of VEGF-family genes and whether these associations persisted after adjustment for amyloid and tangles (**Supplementary Table S7**). Across the tested VEGF-family genes and cell subclasses, three associations were significant after FDR correction (**Figure 2B**). *FLT1* expression was higher in Microglia PVM from *APOE* ε4 carriers than from non-carriers (logFC = 0.521, P_FDR_ = 4.61 × 10^−6^), the strongest genotype-associated difference among VEGF-family genes, and was also higher in VLMCs (logFC = 0.427, P_FDR_ = 0.024). *NRP1* expression in L6 CT excitatory neurons was lower in carriers (logFC = –0.119, P_FDR_ = 0.024).

After adjustment for amyloid and tangles in models fitted to the same donors (**Figure 2B**), the *APOE* ε4 association with microglial *FLT1* expression remained significant (logFC = 0.385, P_FDR_ = 0.02), a 27% reduction from the matched base estimate. In contrast, *FLT1* expression in VLMCs (logFC = 0.316, P_FDR_ = 0.47) and *NRP1* in L6 CT neurons (logFC = – 0.058, P_FDR_ = 0.71) no longer reached FDR significance after pathology adjustment. The *APOE* ε4 effect on microglial *FLT1* expression is therefore largely independent of Aβ and tangle burden. Notably, Microglia PVM and VLMCs are also the two subclasses in which *APOE* ε4 adjustment attenuated *FLT1* associations with AD endophenotypes (**Figure 1A–D**), linking that attenuation to higher *FLT1* expression in *APOE* ε4 carriers.

### Supertype-resolved analysis of microglial *FLT1* expression

To deconvolve which microglial subpopulations drove this robust subclass-level signal, we examined single-nucleus transcript distributions across microglial supertypes (**Figure 2C-D, Supplementary Table S8**). We found that *FLT1* expression in microglia PVM was relatively sparse. Across 118,376 microglial nuclei from 582 donors, 10.1% contained at least one *FLT1* UMI, only 3.9% contained two or more, and *FLT1* accounted for 0.54 UMIs per 10,000 total UMIs. Despite this sparse baseline distribution, single-nucleus resolution isolated a dramatic enrichment within specific states: *FLT1* was disproportionately concentrated in Micro PVM_4-SEAAD, a supertype characterized by proliferative and lipid-associated features^22^. Overall, 27.6% of Micro PVM_4 nuclei were *FLT1*-positive. Although this supertype represented only 5.3% of microglia PVM nuclei, it accounted for 23.9% of total microglial *FLT1* UMIs. Its *FLT1* transcript abundance was 5.2-fold that of Micro PVM_2, the most abundant microglial supertype (rate ratio [RR] = 5.2, *P*_FDR_ = 2.5 × 10^−166^). Micro PVM_4 consistently ranked highest in both *FLT1* detection and abundance in all 20,000 draws from the estimated sampling distributions and across sensitivity model specifications (**Supplementary Table S8A**).

When examining *APOE* ε4-associated differences in *FLT1* abundance across microglial supertypes (**Figure 2E**, **Supplementary Table S8B**), higher expression in carriers was observed in Micro PVM_4 (RR = 1.44, *P*_FDR_ = 0.019), Micro PVM_2 (RR = 1.44, *P*_FDR_ = 1.2 × 10^−4^), and Micro PVM_2_3 (RR = 1.67, *P*_FDR_ = 4.9 × 10^−5^). After adjustment for amyloid and tangles, the carrier associations remained significant in Micro PVM_2 (RR = 1.25, *P*_FDR_ = 0.046) and Micro PVM_2_3 (RR = 1.45, *P*_FDR_ = 0.009). The adjusted association in Micro PVM_4 was also positive (RR = 1.25) but did not reach FDR significance (*P*_FDR_ = 0.24;). No statistically significant heterogeneity in carrier-associated rate ratios was detected across supertypes (likelihood-ratio *P* = 0.064).

Although Micro PVM_4 exhibited the highest *FLT1* abundance, it remained unclear whether this supertype also accounted for the positive association between microglial *FLT1* expression and AD pathology observed at the subclass level. We therefore examined *FLT1-*pathology associations within individual microglial supertypes using NEUBLA (**Supplementary Table S8C, Figure 2F**). Higher amyloid was associated with increased *FLT1* expression in Micro PVM_2_3 (logFC = 0.316, *P*_FDR_ = 8.1 × 10^−5^), Micro PVM_2 (logFC = 0.220, *P*_FDR_ = 2.0 × 10^−4^) and Micro PVM_3 (logFC = 0.215, *P*_FDR_ = 0.008), whereas no significant association was detected in Micro PVM_4 (logFC = 0.074, *P*_FDR_ = 0.48). For tangles, a significance association was detected only in Micro PVM_2 (logFC = 0.152, *P*_FDR_ = 0.004). Thus, although Micro PVM_4 showed the greatest *FLT1* enrichment, significant pathology-associated increases in *FLT1* expression were detected across other, more abundant microglial supertypes. These findings distinguish the microglial state with the highest *FLT1* abundance from those exhibiting detectable *FLT1* associations with AD neuropathology.

Together, these findings indicate that *APOE* ε4 is associated with cell-type-selective differences in VEGF-family gene expression, with microglial *FLT1* representing the most robust association after accounting for amyloid and tangles. At supertype resolution, *FLT1* expression was disproportionately enriched in Micro PVM_4-SEAAD, whereas the *APOE* ε4- and Aβ-associated increase were observed across the major microglial supertypes rather than being confined to this cell population.

### Contrasting neuropathological relationships of *APOE* ε4-associated regulons

To explore the regulatory context of the *APOE* ε4-associated VEGF expression differences, we examined transcription factor regulon activity across cell subclasses. Of the 38 regulons associated with *APOE* ε4 in base models without pathology adjustment (*P*_FDR_ < 0.05), two contained VEGF-family genes among their predicted targets: *PPARG*(+) in Microglia PVM, with *FLT1* as a predicted target, and *SP3*(+) in L6 IT neurons, with *NRP1* as a predicted target. Both regulons were more active in carriers than in non-carriers (*PPARG*(+): β = 6.0 × 10^−3^, *P*_FDR_ = 0.04; *SP3*(+): β = 3.0 × 10^−3^, *P*_FDR_ = 0.04) (**Supplementary Table S9, Figure 3A**). Consistent with the higher *PPARG*(+) activity, *FLT1* expression was also higher in carrier microglia, whereas *NRP1* expression in L6 IT neurons did not differ significantly by genotype despite higher *SP3*(+) activity. Because carriers also have greater amyloid and tangles, we examined the relationships between regulon activity, amyloid and tangles using pathology-adjusted models, formal mediation analyses and complementary sensitivity analyses (**Figure 3B-F**, **Supplementary Fig. 1**, **Supplementary Tables S9-S14**), which revealed contrasting relationships between the two regulons and AD neuropathology.

**Figure 3.**
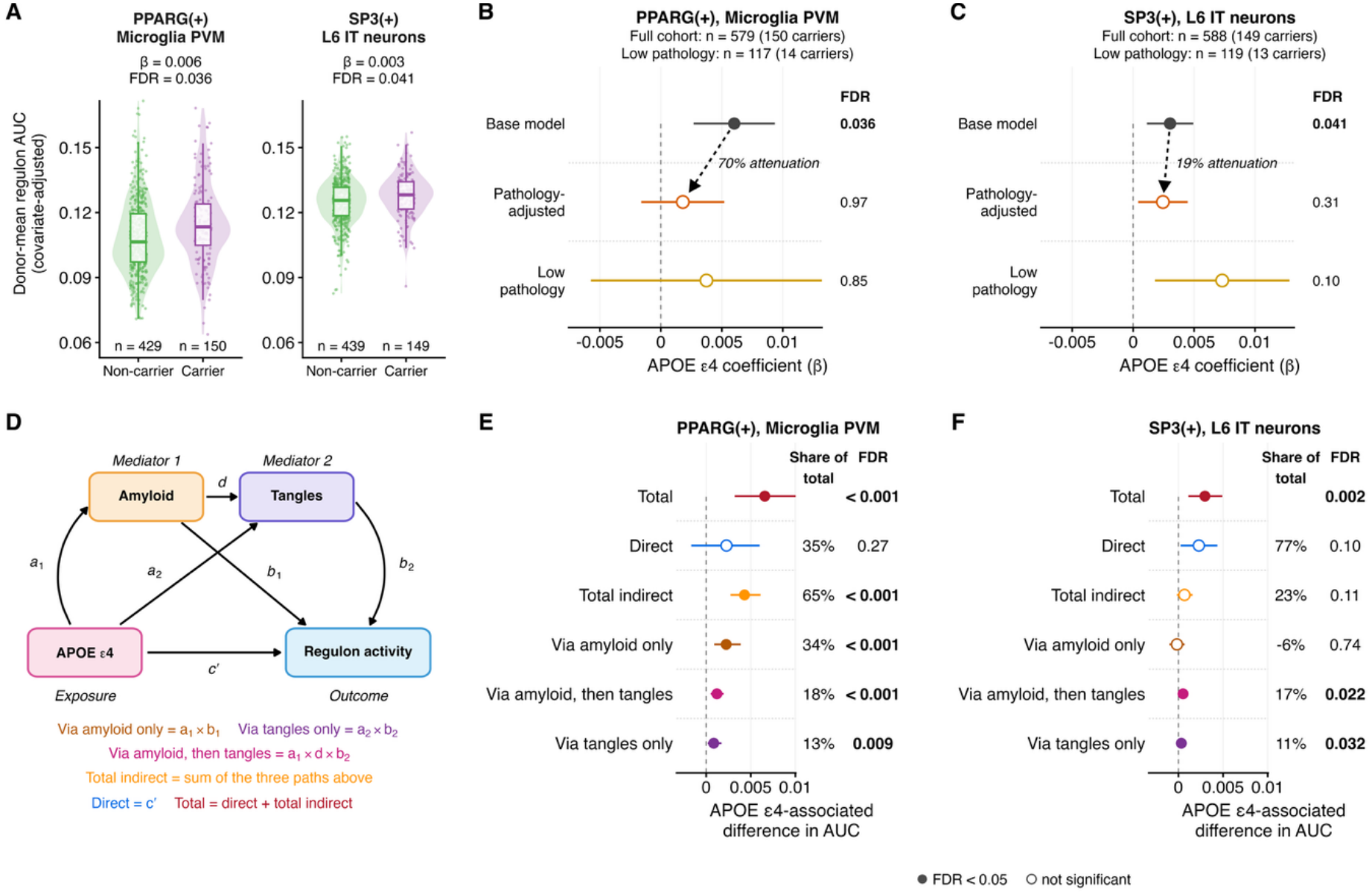
Distinct *APOE* ε4 associations and neuropathological mediation patterns of microglial *PPARG*(+) and neuronal *SP3*(+) regulon activity. **(A)** Donor-level regulon activity in *APOE* ε4 non-carriers and carriers for *PPARG*(+) in Microglia PVM and *SP3*(+) in L6 IT neurons. Each point is one donor’s mean regulon activity (AUC) across their cells after removing the effects of covariates estimated in the base linear mixed model; the *APOE* ε4 term was retained. Violins show the distribution and boxes the median and interquartile range. β and FDR are the *APOE* ε4 coefficient and its Benjamini–Hochberg-adjusted *P* value from the cell-level base model. **(B, C)** *APOE* ε4 coefficients (β) with 95% confidence intervals for *PPARG*(+) in Microglia PVM (B) and *SP3*(+) in L6 IT neurons (C), from linear mixed models of cell-level AUC with a donor random intercept: the base model (grey), the same model additionally adjusted for amyloid and tangles in the same donors (pathology-adjusted, orange), and the base model refitted in donors in the lowest tertile of both amyloid and tangles (low pathology, gold). Dashed lines connect the base and pathology-adjusted estimates, and labels give the percentage attenuation of the coefficient after adjustment. FDR, Benjamini–Hochberg correction across regulons within each cell subclass and model. **(D)** Schematic of the joint serial mediation model relating *APOE* ε4 carrier status (exposure) to donor-level regulon activity (outcome), with amyloid and tangles as sequential mediators (amyloid upstream of tangles). The total association is decomposed into three indirect components, through amyloid only (a₁b₁), through amyloid acting via tangles (a₁db₂) and through tangles independently of amyloid (a₂b₂), and a direct component (c′); the definitions below the diagram use the colours of E and F. Arrows represent specified statistical pathways rather than established causal relationships. **(E, F)** Joint serial mediation of the *APOE* ε4-associated difference in *PPARG*(+) activity in Microglia PVM (E) and *SP3*(+) activity in L6 IT neurons (F). Points show estimates and horizontal lines 95% confidence intervals from 2,000 donor bootstrap resamples, in units of regulon AUC. Share of total is the proportion of the total association carried by each component; a negative share indicates a component opposite in sign to the total. FDR, Benjamini–Hochberg correction within each cell subclass for each component. Filled symbols and bold values indicate *P*_FDR_ < 0.05.

### Neuropathological coupling of microglial *PPARG*(+) activity

Adjustment for amyloid and tangles reduced the *APOE* ε4 coefficient for *PPARG*(+) by 70.1% (β = 6.0 × 10^−3^ to 1.8 × 10^−3^; *P*_FDR_ = 0.97; **Figure 3B**). Joint serial mediation gave a concordant decomposition (**Figure 3D-E**, **Supplementary Table S10A**): of the total *APOE* ε4 effect (6.6 × 10^−3^; *P*_FDR_ < 0.001), 65.4% was carried by pathology (total indirect effect 4.3 × 10^−3^; *P*_FDR_ < 0.001), and the direct effect was not significant (2.3 × 10^−3^; *P*_FDR_ = 0.27). All three pathology paths contributed: amyloid alone accounted for 34.2% of the total effect (2.2 × 10^−3^; *P*_FDR_ < 0.001), amyloid acting through tangles for 18.3% (1.2 × 10^−3^; *P*_FDR_ < 0.001) and tangles independently of amyloid for 12.9% (0.85 × 10^−3^; *P*_FDR_ = 0.009).

In reverse-direction mediation models (**Supplementary Fig. 1**, **Supplementary Table S10B)**, *PPARG*(+) activity carried 11.7% of the *APOE* ε4 association with amyloid (indirect effect 0.083 s.d.; *P*_FDR_ < 0.001) and 14.1% of the association with tangles (0.088 s.d.; *P*_FDR_ < 0.001). With amyloid placed upstream of *PPARG*(+) in a serial model of tangles, the path through amyloid acting on *PPARG*(+) remained significant (4.0%; *P*_FDR_ < 0.001), whereas the path through *PPARG*(+) independent of amyloid did not (3.7%; *P*_FDR_ = 0.12). Indirect associations were therefore detected under both orderings, which these cross-sectional data cannot distinguish; in the reverse ordering, *PPARG*(+) activity carried no significant path to tangles independent of amyloid.

In donors with low amyloid and tangles (both at or below the 33rd percentile; **Figure 3BSupplementary Table S11**), the *APOE* ε4 coefficient for *PPARG*(+) was 3.7 × 10^−3^ (*P*_FDR_ = 0.85), between the base and pathology-adjusted estimates based on the full cohort (**Figure 3B**). *APOE* ε4 × amyloid and *APOE* ε4 × tangle interactions were not significant (**Supplementary Table S12**). In genotype stratified models, *PPARG*(+) activity was positively associated with tangle burden in non-carriers (β = 3.6 × 10^−3^, *P*_FDR_ = 0.04) but not significant in carriers (β = 3.5 × 10^−3^, *P*_FDR_ = 0.7; **Supplementary Fig. 2**, **Supplementary Table S13**). Most of the *APOE* ε4 association with microglial *PPARG*(+) activity is therefore linked to amyloid and tangles. Interestingly, the *APOE* ε4-associated increase in microglial *FLT1* expression was attenuated by only 27% after the same adjustment and remained significant (logFC = 0.524 to 0.385; *P*_FDR_ = 0.02). These divergent responses suggest that *APOE* ε4-associated *FLT1* upregulation extends beyond the pathology-linked *PPARG*(+) regulatory program, pointing to broader regulatory mechanisms governing microglial *FLT1* expression in *APOE* ε4 carriers.

### Direct genetic programming of neuronal *SP3*(+) activity

*SP3*(+) activity in L6 IT neurons showed a contrasting pattern. Pathology adjustment reduced the *APOE* ε4 coefficient by only 19.4% (β = 3.0 × 10^−3^ to 2.4 × 10^−3^; *P*_FDR_ = 0.31; **Figure 3C**). In the joint serial mediation model (**Figure 3D, 3F**, **Supplementary Table S10A**), 77.1% of the total *APOE* ε4 effect (3.0 × 10^−3^; *P*_FDR_ = 0.002) lay in the direct component, whose 95% CI excluded zero but which did not survive FDR correction (2.3 × 10^−3^; nominal P = 0.025; *P*_FDR_ = 0.105); the total indirect effect was not significant (0.7 × 10^−3^, 22.9%; *P*_FDR_ = 0.109). Within the indirect component, the two paths through tangles were each significant, amyloid acting through tangles accounting for 17.4% of the total effect (0.5 × 10^−3^; *P*_FDR_ = 0.022) and tangles independently of amyloid for 11.0% (0.3 × 10^−3^; *P*_FDR_ = 0.032), whereas the amyloid-only path was near zero (–0.17 × 10^−3^; *P*_FDR_ = 0.74) and offset part of the tangle-mediated effect. The combined tangle-mediated share (28.4%) matches the 26.7% estimated with tangle burden as a single mediator.

Reverse-direction models likewise showed little amyloid-related association (**Supplementary Fig. 1**, **Supplementary Table S10B**). *SP3*(+) activity carried 1.3% of the *APOE* ε4 association with amyloid (*P*_FDR_ = 0.35) and 4.3% of the association with tangles (*P*_FDR_ = 0.013); with amyloid upstream, neither the path through amyloid acting on *SP3*(+) (0.4%; *P*_FDR_ = 0.43) nor the path through *SP3*(+) independent of amyloid (3.1%; nominal P = 0.029; *P*_FDR_ = 0.091) reached significance after FDR correction. Across both pathway orderings, *SP3*(+) activity showed tangle-related indirect associations, whereas evidence for an amyloid-only pathway was limited. In low-pathology donors (**Figure 3C**, **Supplementary Table S11**), the *APOE* ε4 coefficient for *SP3*(+) remained positive and at least as large as in the full cohort (β = 7.3 × 10^−3^ versus 3.0 × 10^−3^; *P*_FDR_ = 0.10). The *APOE* ε4 × pathology interactions were not significant (**Supplementary Table S12**), and no significant association after FDR correction between *SP3*(+) activity and amyloid or tangle burden was detected in either genotype stratum (**Supplementary Table S13**). The *APOE* ε4 association with neuronal *SP3*(+) activity therefore showed a larger estimated component not mediated through measured amyloid and tangles, although this direct component did not survive FDR correction. Smaller indirect components involving tangle burden were also detected, whereas the amyloid-only pathway was not significant.

Neither regulon’s *APOE* ε4 association differed significantly by sex: *APOE* ε4 × sex interactions were not significant, and no *APOE* ε4 effect reached significance after FDR correction within female or male donors (**Supplementary Table S14**). Together, these findings reveal two distinct patterns of *APOE* ε4-associated VEGF transcriptional regulation: a microglial *PPARG*(+) program strongly linked to amyloid and tau pathology, and a neuronal *SP3*(+) program characterized by a predominantly direct, genotype-associated component rather than pathology-mediated regulation.

## Discussion

Using single-nucleus transcriptomic profiles from 613 ROS/MAP donors, comprising approximately 2.6 million nuclei across 24 transcriptionally subclasses, we investigated how *APOE* ε4 status relates to cell type-specific VEGF-family gene expression and regulatory programs in the context of AD endophenotype. Building on our previous identification of cell-specific VEGF–AD associations in DLPFC, this study examined whether these relationships were robust to *APOE* ε4 adjustment and whether *APOE* ε4-associated transcriptional programs could be identified. The results support selective rather than global remodeling of VEGF-family biology by *APOE* ε4. Most VEGF–AD associations remained detectable after *APOE* ε4 adjustment, more than a quarter were genotype-sensitive, and *APOE* ε4 was associated with cell type-specific differences in VEGF-family expression and regulatory activity, some closely linked to neuropathology burden and others largely persisting after adjustment for it.

The strongest *APOE* ε4-associated VEGF signal was *FLT1* in Microglia PVM, supported by convergent evidence across differential expression, endophenotype association, and regulon analyses. *FLT1* expression was significantly elevated in *APOE* ε4 carriers, remained higher after adjustment for amyloid and tangles, and was positively associated with amyloid after genotype adjustment. These findings were accompanied by elevated activity of the *PPARG*(+) regulon, whose predicted targets include *FLT1*. These observations extend our previous reports implicating *FLT1* signaling in AD pathology and cognitive decline across transcriptomic and proteomic measurements,^5,6,8^ and provide complementary evidence supporting the microglial *FLT1*–*APOE* ε4–amyloid relationship and a potential regulatory context. *FLT1* participates in microglia chemotaxis and proliferation in response to Aβ^15,23,24^, and elevated microglial *FLT1* in *APOE* ε4 carrier is consistent with a shift toward a more activated, pathology-responsive microglial state.

Further analysis across microglial supertypes revealed that *FLT1* expression was preferentially enriched in Micro PVM_4, a lipid-associated microglial population identified in the SEA-AD atlas^25^. Supporting the AD relevance of this population, a recent study identified an inflammatory, antigen-presenting microglial state (Mic_2) that aligns with SEA-AD Micro PVM_4 and is associated with late plaque-induced gene programs enriched in pTau-rich tissue environments at the Aβ-tau pathological transition^26^. These programs included inflammatory, antigen-presentation, and lipid-metabolism pathways, highlighting the involvement of this microglial state in AD-related pathological responses. Interestingly, despite its marked *FLT1* enrichment, Micro PVM_4 did not show a significant association between *FLT1* expression and amyloid or tangle burden. Instead, significant associations were detected in other, more abundant microglial supertypes, suggesting that the cellular distribution of *FLT1* transcripts and the states exhibiting pathology-associated transcriptional changes are not necessarily coincident. This distinction suggests that *FLT1* may be a prominent transcriptional feature of Micro PVM_4, while its expression in other microglial states varies more detectably with AD pathology. Notably, late plaque-induced programs were also observed in cognitively intact centenarians with substantial amyloid but limited tau pathology^26^, indicating that activation of this state does not necessarily lead to tau tangle accumulation or neurodegeneration. Thus, although the enrichment of *FLT1* in Micro PVM_4 provides a potential cellular context for its involvement in AD-related microglial responses, whether *FLT1* contributes directly to these state transitions remains to be determined.

*FLT1*’s inferred regulator in this study, *PPARG*, encodes PPARγ, a ligand-activated transcription factor involved in lipid and glucose metabolism as well as regulation of inflammatory responses in microglia^27,28^. PPARγ agonism suppresses inflammatory microglial responses and, in AD models, promote processes associated with amyloid clearance and improved cognitive performance^29–31^. In our data, indirect associations between *APOE* ε4, *PPARG*(+) activity and pathology were detected under both mediation pathway orderings, compatible with *PPARG*(+) activity responding to amyloid pathology, contributing to pathology-related processes, or both. Clinical evidence on genotype-specific PPARγ effects is mixed: a randomized phase II trial of the PPARγ agonist rosiglitazone in mild-to-moderate AD showed no overall efficacy but suggested cognitive improvement in *APOE* ε4 non-carriers in a genotype-stratified analysis^30^, and subsequent phase III trials found no benefit in either genotype group^32^. Pharmacological PPARγ activation and inferred *PPARG*(+) regulon activity are related but not equivalent measures; in our data, *APOE* ε4 did not detectably change how *PPARG*(+) activity tracked amyloid or tangles, and was associated with *PPARG*(+) activity largely through the greater pathological burden of carriers. Higher *PPARG*(+) activity in carrier microglia may therefore represent a pathology-responsive or compensatory regulatory program, although activity scores from cross-sectional data cannot determine whether this response is protective, maladaptive, or insufficient.

These observations provide a basis for a working model (**Figure 4**) in which *APOE* ε4-associated pathological accumulation activates a *PPARG*-dependent transcriptional program in Microglia PVM that includes *FLT1* upregulation, a pathology-amplified regulatory circuit that may reinforce microglial activation during AD progression. Consistent with this, adjustment for amyloid and tangles substantially attenuated the *APOE* ε4-*PPARG*(+) association, and formal mediation analysis estimated that pathological burden accounts for approximately 70% of the total *APOE* ε4 effect on *PPARG*(+) activity. Our independent compositional analysis (data not shown) additionally estimated a higher Microglia PVM proportion in *APOE* ε4 carriers, but the estimate did not meet our credibility threshold (0.8), and the effect was attenuated after pathology adjustment by about a third. Notably, the same models did reveal a higher amyloid being credibly associated with an increased relative proportion of Microglia PVM, with a much larger effect than genotype alone, consistent with the expected microglial response to AD pathology. This raises the possibility that increased cellular abundance and cell-intrinsic transcriptional activation jointly contribute to elevated tissue-level *FLT1* expression. Whether *PPARG* directly regulates *FLT1* in human AD microglia remains to be determined experimentally.

**Figure 4.**
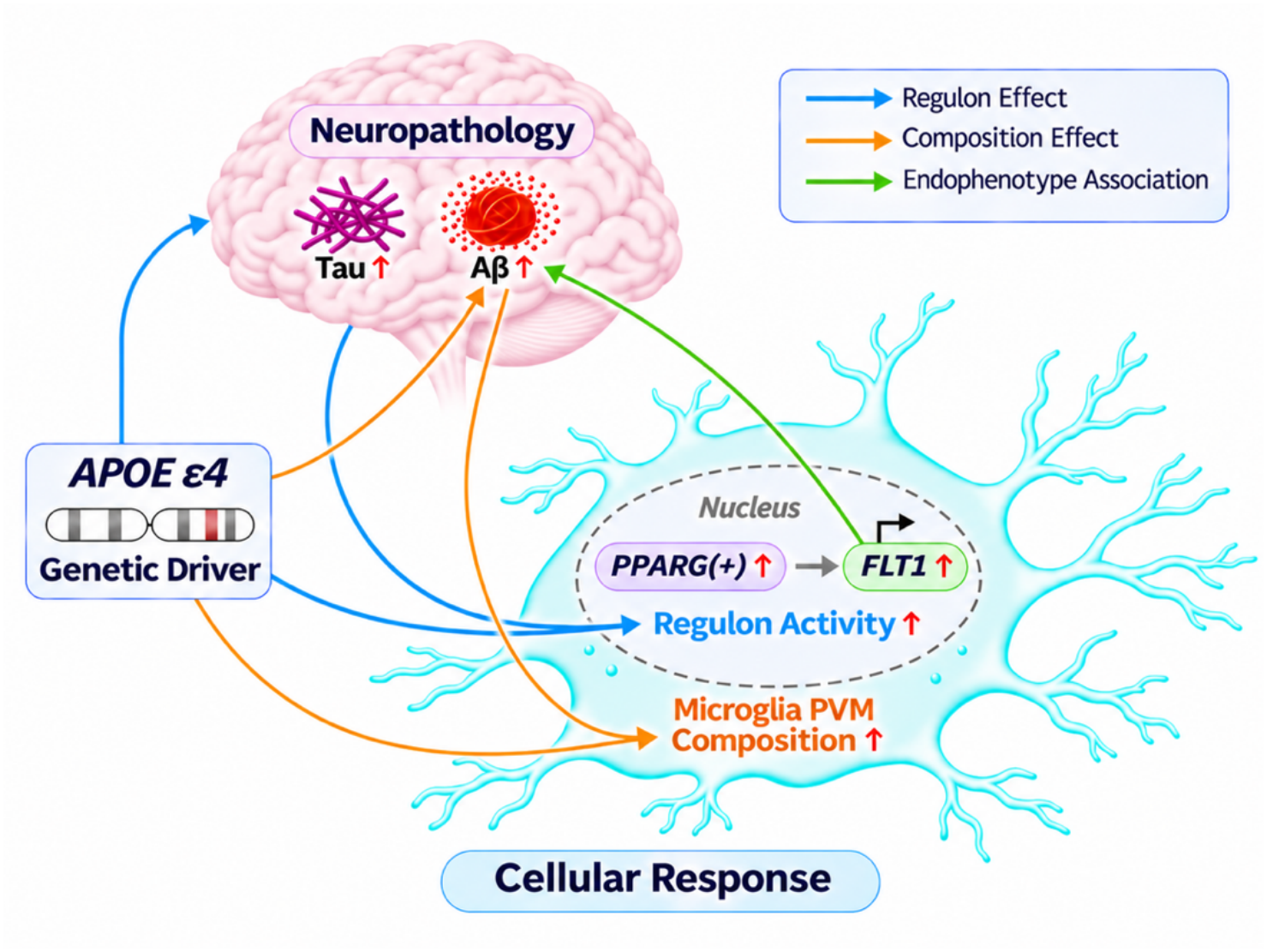
Proposed model linking *APOE* ε4, neuropathology, and microglial *PPARG*(+) regulon activity. *APOE* ε4 carrier status is associated with greater AD neuropathological burden, including increased amyloid and tangles. Regulon analyses identified elevated *PPARG*(+) activity in Microglia PVM of *APOE* ε4 carriers, with joint serial mediation analysis estimating that neuropathology statistically accounted for approximately 65% of this association. *FLT1*, an inferred target of the *PPARG*(+) regulon, also showed higher expression in carriers that persisted after pathology adjustment, suggesting a potential regulatory connection that remains to be experimentally validated. Exploratory compositional analysis suggested an increased relative abundance of Microglia PVM in carriers, although this association did not meet the predefined credibility threshold and was attenuated after adjustment for amyloid. Greater microglial abundance could potentially contribute to elevated tissue-level *FLT1* expression. Separately, microglial *FLT1* expression remained positively associated with amyloid after adjustment for *APOE* ε4 carrier status. Blue, orange, and green arrows represent regulon-related, compositional, and *FLT1*–Aβ associations, respectively. The schematic integrates observed associations with proposed regulatory relationships; the arrows do not establish causality or a functional feedback mechanism. The illustration was generated using ChatGPT (OpenAI) based on an author-developed conceptual sketch, with scientific content reviewed and edited by the authors.

The neuronal *SP3*-*NRP1* finding provides a complementary example of how *APOE* ε4-associated regulatory changes may extend beyond microglia or through pathology. *SP3*-associated regulon activity was increased in L6 IT excitatory neurons in *APOE* ε4 carriers, with *NRP1*, an essential co-receptor for several VEGF-family ligands with established roles in vascular, neuronal and axonal signaling^33,34^, among the predicted targets. Unlike the strongly pathology-linked *PPARG*(+) program, the *SP3*(+) association was only attenuated by a small fraction (19%) after adjustment for neuropathology, and 77% of it was assigned to the estimated direct component in mediation analysis, with a smaller component through tangles and no significant amyloid-only indirect effect. Neither the adjusted coefficient nor the direct component survived FDR correction, but the contrast points to a neuronal regulatory response that is more directly genotype-associated and less dependent on measured neuropathology. *APOE* ε4 can influence neuronal function through mechanisms not fully captured by amyloid and tangles, including neuron-intrinsic effects of stress-induced *APOE* ε4 expression and disruption of neuron-glia lipid metabolic interactions^35–37^. The elevated *SP3*(+) activity observed in deep-layer excitatory neurons may represent a transcriptional correlate of such genotype-associated processes. Interestingly, *NRP1* itself showed distinct *APOE* ε4-associated patterns across layer six excitatory neurons; In L6 IT neurons, *NRP1* expression did not differ by genotype despite higher *SP3*(+) activity, whereas in L6 CT neurons *NRP1* expression was lower in carriers, an association attenuated by half after pathology adjustment, and lower L6 CT-*NRP1* expression was associated with more detrimental outcomes across all five AD endophenotypes examined, robust to *APOE* ε4 adjustment, extending the previously reported association of *NRP1* with more favorable AD endophenotypes^6,8^. These findings suggest subclass-specific *APOE* ε4-associated regulation involving *NRP1*, although a functional connection between *SP3*(+) activity and *NRP1* expression remains to be established.

Taken together, our findings indicate that *APOE* ε4 is associated with selective, cell-type-specific differences in VEGF-related transcription rather than uniform changes across the VEGF signaling system. Most VEGF-endophenotype associations remained robust to *APOE* ε4 adjustment, suggesting that a substantial component of VEGF biology in AD operates independently of *APOE* ε4 genotype. At the same time, *APOE* ε4 was associated with a selective microglial *FLT1* program and with differences in the distribution of neuronal and vascular VEGF associations across genotype strata. This is consistent with the broader view of *APOE* ε4 as a cell-type-specific modifier of lipid metabolism, immune responses, and neurovascular function rather than a uniform transcriptional amplifier^38–40^. For therapeutic interpretation, this argues for considering specific ligand-receptor pairs, cellular compartments, disease stage, and *APOE* genotype, rather than targeting the VEGF system globally, when evaluating VEGF-directed interventions in AD.

This study has several limitations. The cross-sectional postmortem design precludes inference about the temporal order of *APOE* ε4-associated pathology and VEGF transcriptional changes. Moreover, the computationally inferred gene regulatory network and regulon activity require experimental validation. Additionally, nuclear transcript abundance also does not resolve *FLT1* isoforms (e.g. the soluble FLT1) or receptor activity, hence, higher *FLT1* transcript levels need not translate into greater FLT1 signaling. Finally, the analysis was restricted to the DLPFC tissue in a largely European-ancestry cohort, limiting generalizability across brain regions and ancestries.

In summary, our analysis identifies selective *APOE* ε4-associated remodeling of VEGF-family transcriptional programs across human cortical cell types, with more than a quarter of VEGF–AD associations sensitive to genotype and microglial *FLT1* emerging as the most robust genotype-associated expression signal. The strongest evidence implicates a pathology-linked *PPARG*-*FLT1* regulatory program in Microglia PVM, whereas neuronal *SP3*(+) activity points to a distinct, more directly genotype-associated regulatory response, which may reflect *APOE* ε4-related attenuation of neuroprotective VEGF programs in specific deep-layer excitatory neurons. These findings extend our previous cell-type-resolved VEGF–AD observations, nominate microglial *FLT1* and *PPARG* activity as priorities for mechanistic investigation, and provide a rationale for genotype-informed approaches to studying and potentially targeting VEGF-family pathways in AD.

## Methods

### Study participants

The participants included in this study were from two longitudinal clinical-pathological cohort studies, including the Religious Orders Study and the Rush Memory and Aging Project (ROS/MAP). Each study was approved by an Institutional Review Board (IRB) of Rush University Medical Center. At enrollment, all participants were free of known dementia and agreed to annual clinical evaluation and brain donation^41–43^. All signed informed and repository consents and an Anatomic Gift Act for brain donation.

Only participants with the readily available phenotypic data, *APOE* genotype data, and a PMI less than 48 hours were included (with the longest PMI of 41 hours), which yielded 613 participants, all of whom reported to be non-Hispanic White. Among these 613 participants, 385 were female and 228 were male; 156 had at least one copy of the *APOE* ε4 allele (*APOE* ε4 carriers), and 457 were *APOE* ε4 non-carriers.

### AD neuropathologic, cognitive, and diagnostic endophenotypes

AD neuropathologic, cognitive, and diagnostic endophenotypes within the ROS/MAP cohort are defined or derived from the ROS/MAP Research Resource Sharing Hub at the Rush Alzheimer’s Disease Center (RADC, https://www.radc.rush.edu/docs/var/variables.htm). Five AD-related endophenotypes were assessed in this study: three RADC defined variables include quantitative Aβ load (amyloid), PHF tau tangle density (tangles), and last global cognitive function, as previously reported^44–48^, and two derived endophenotypes include longitudinal cognitive slope and clinical diagnosis of Alzheimer’s dementia with pathology confirmation.

Aβ load represents the mean square-root-transformed area occupied by Aβ assessed with image analysis across eight brain regions: angular gyrus, anterior cingulate cortex, calcarine cortex, entorhinal cortex, hippocampus, inferior temporal cortex, midfrontal gyrus, and superior frontal cortex. PHF tau tangle density assessed by stereology corresponds to the mean square-root-transformed tangle density across the same eight regions. These measures harmonize historical immunohistochemistry-based assessments and are now quantified with digital pathology measurements and are calculated when data from at least four regions are available^49^.

Global cognitive function was assessed with a composite measure derived from standardized scores across a battery of 19 cognitive tests. For cross-sectional analyses, we used each donor’s last available global cognition score before death. Longitudinal cognitive change was represented by a person-specific annualized cognitive slope estimated from repeated global cognition measurements using a linear mixed-effects model. More negative slope values indicate more rapid cognitive decline.

Clinical AD diagnosis with pathology confirmation were derived from integrating neuropathologic and clinical cognitive criteria. Donors were classified as pathology-positive AD dementia when they had Braak stage ≥ 3, CERAD score ≤ 2, and a clinical cognitive diagnosis of 4 or 5. Pathology-negative cognitively normal controls were defined by Braak stage < 3, CERAD score > 2, and a clinical cognitive diagnosis of 1. This binary diagnosis was analyzed in parallel with the four continuous neuropathologic and cognitive endophenotypes.

### Single-nucleus RNA Sequencing Dataset

DLPFC brain specimens from ROS/MAP participants were collected by the RADC and processed at Columbia University Medical Center, including sample processing, library preparation and RNA sequencing of single nuclei. Detail methods can be found in the previous report^50^.

Processed SEA-AD IAC snRNAseq data, generated by the Seattle Alzheimer’s Disease Brain Cell Atlas (SEA-AD) consortium by reprocessing and integrating ten publicly available snRNAseq datasets derived from 707 donors’ postmortem PFC (Brodmann area 9) tissues, was downloaded from AD Knowledge Portal (syn64410371). Detailed methods of generating this dataset can be found in the previous report^25^. Cells were mapped to the NIH’s Brain Research through Advancing Innovative Neurotechnologies (BRAIN) Initiative - Cell Census Network (BICCN)-based A9 taxonomy, which resulted in 24 transcriptomic subclasses including nine inhibitory neuronal subclasses (Lamp5, Lamp5 Lhx6, Pax6, Sncg, Vip, Sst Chodl, Sst, Pvalb, Chandelier), nine excitatory neuronal subclasses (L2/3 IT, L4 IT, L5 IT, L6 IT, L5 ET, L6 CT, L6b, L6 IT Car3, L5/6 NP), six non-neuronal subclasses (Astrocytes, Oligodendrocyte Precursor Cells (OPCs), Oligodendrocytes, Endothelial cells, VLMCs, and Microglia PVM).

Raw gene expression was normalized with the pp.normalize_total function with target_sum = 1e4, followed by the pp.log1p function from the scanpy package (v1.11.4) in Python (v3.11). Cells were removed from downstream analyses if they had: 1) less than 1,000 total RNA unique molecular identifiers (UMIs), 2) less than 1,000 genes detected, 3) >= 5% mitochondrially-mapped reads, or 4) doublet scores >= 0.2.

### *APOE* genotyping

Genomic DNA was obtained from frozen postmortem brain tissue from ROS/MAP participants. *APOE* genotyping was performed by Polymorphic DNA Technologies (Alameda, CA, USA) using two single-nucleotide polymorphisms (rs429358 and rs7412) located in exon four of the *APOE* gene. Genotyping was conducted blinded to participants’ clinical and neuropathological information^51^.

### Differential Expression and Association Analyses

Cell type-specific differential expression analyses were performed using the Nebula R package (v1.5.6), which fits negative binomial mixed models for snRNA-seq data while accounting for within-donor correlation^52^. Nebula was run using default settings. Analyses were conducted separately within each cell subclass using raw gene counts as the response variable and the total number of UMIs as the offset factor.

Five AD endophenotypes (explained in detail above) were tested, each as the variable of interest in a separate model: Aβ load, PHF tau tangle density, global cognition at last visit, the rate of global cognitive decline and clinicopathologic AD diagnosis. Amyloid, tangles, global cognition and cognitive decline were modeled as continuous variables and clinicopathologic AD diagnosis as a binary contrast. All models included a common set of covariates consisting of age at death, postmortem interval, number of detected genes per nucleus, and snRNA-seq chemistry. PMI and the number of detected genes were min-max normalized within each cell subclass. Sex and *APOE* ε4 carrier status were included as covariates or interaction terms depending on the model. For cognition-related analyses, years between the final cognitive assessment and death was included as an additional covariate. Participants with more than five years between their final cognitive assessment and death were excluded from cognition analyses.

Lowly expressed genes were removed using Nebula default filtering criteria (counts detected in fewer than 0.5% of cells or in fewer than five cells) to obtain accurate estimates of overdispersion parameters. Association models were retained for downstream analyses only when the convergence score equaled 1 and the estimated subject-level overdispersion parameter was less than 1.

(1) AD Endophenotype Association Models

Associations between gene expression and AD endophenotypes were evaluated using the following model:

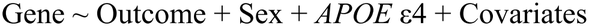

where “Outcome” represents an AD-related pathological or cognitive measure.

(2) APOE ε4 Differential Expression Models

To identify baseline differences in gene expression between *APOE* ε4 carriers and non-carriers, the following model was fitted:

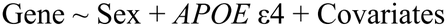

To assess whether *APOE* ε4-associated expression differences were explained by co-occurring neuropathology, a pathology-adjusted model additionally included amyloid and tangles:

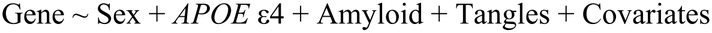

For comparison, both models were refitted on the same donors (610 donors, 155 *APOE* ε4 carriers), namely those with available amyloid and tangle measurements. Attenuation of the *APOE* ε4 effect was calculated as 1 - |β_adjusted| / |β_base|. The change in the coefficient was tested with a Hausman-type statistic,

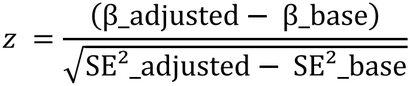

which is approximately valid for nested models fitted to the same nuclei and donors.

(3) APOE ε4 Interaction Models

To determine whether gene-endophenotype associations differed according to *APOE* ε4 carrier status, we fitted:

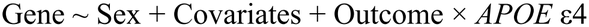

(4) Sex × *APOE* ε4 × Outcome Interaction Models

To investigate whether *APOE* ε4-dependent gene-endophenotype associations were further modified by sex, we fitted a three-way interaction model:

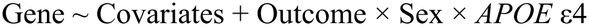

This model simultaneously estimates the main effects of sex and *APOE* ε4, all lower-order interaction terms, and the three-way interaction coefficient. The three-way interaction term tests whether *APOE* ε4-associated gene-endophenotype relationships differ between males and females.

Sex was coded with females as the reference category and *APOE* ε4 status was coded with non-carriers as the reference category.

(5) Stratified Analyses

To facilitate interpretation of interaction effects, complementary stratified analyses were performed.

For APOE ε4-stratified analyses, models were fitted separately in *APOE* ε4 carriers and non-carriers using:

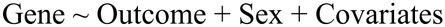

and

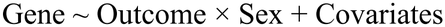

These models were used to characterize outcome-associated expression changes and sex-dependent outcome associations within each *APOE* ε4 subgroup.

For sex-stratified analyses, models were fitted separately in females and males:

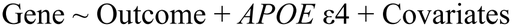

and

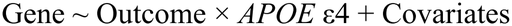

These models were used to characterize outcome-associated expression changes and *APOE*

ε4-dependent outcome associations within each sex.

### L2/3 IT subclass partitioning

The L2/3 IT transcriptomic subclass contains approximately 501,000 nuclei, exceeding the maximum integer storage limit (2³¹-1) of sparse matrix representations in R and precluding direct processing of the full subclass count matrix within the Nebula framework. To address this computational constraint, the L2/3 IT h5ad count file was partitioned into two approximately equal parts based on supertype membership prior to Nebula analysis. L2/3 IT part 1 comprised supertypes L2/3 IT_1 and L2/3 IT_6 (∼267,000 nuclei) and L2/3 IT part 2 comprised supertypes L2/3 IT_2, L2/3 IT_3, L2/3 IT_5, L2/3 IT_7, L2/3 IT_8, L2/3 IT_10, L2/3 IT_12, and L2/3 IT_13 (∼234,000 nuclei). All Nebula models were run independently on each partition using identical model specifications and covariate structures as described above. The two partitions were treated as independent analytical units throughout all downstream analyses, including FDR correction, which was applied jointly across all gene-subclass-outcome combinations with L2/3 IT part 1 and L2/3 IT part 2 each contributing as separate subclass entries. Results from both partitions are reported separately where L2/3 IT subclass-level findings are discussed.

#### *FLT1* analyses in microglial supertypes

To characterize *FLT1* expression across microglial supertypes, raw UMI counts from Microglia PVM nuclei were aggregated by donor, supertype and 10× method, giving the number of nuclei, *FLT1*-positive nuclei (≥ 1 UMI), *FLT1* UMIs and total UMIs per group. Supertypes with at least 20 donors and 20 *FLT1* UMIs were modelled; all supertypes were retained in descriptive summaries, with shares of nuclei and *FLT1* UMIs calculated over all Microglia PVM nuclei (monocytes, with 12 *FLT1* UMIs, were not modelled). Because *FLT1* is sparsely detected, detection and abundance were modelled separately. Detection was analyzed with a binomial mixed model of *FLT1*-positive nuclei out of all nuclei in each donor-supertype-method group, with supertype, centered log mean UMIs per nucleus and 10× method as fixed effects and a donor random intercept. Abundance was analyzed with a negative binomial (NB2) mixed model of *FLT1* UMI counts, with supertype and 10× method as fixed effects, log total UMIs as an offset and a donor random intercept; supertype-specific dispersion was used, as it had a lower Akaike information criterion than shared dispersion. For each supertype, we estimated the percentage of *FLT1*-positive nuclei and *FLT1* UMIs per 10,000 UMIs with 95% confidence intervals and compared it with the supertype containing the most nuclei (Micro PVM_2), applying Benjamini-Hochberg correction separately to detection and abundance. The probability of each supertype ranking highest was estimated from 20,000 draws of the fixed effects. In sensitivity analyses, rankings were compared with a beta-binomial detection model, a ≥ 2-UMI definition of positivity and shared dispersion.

*APOE* ε4 associations were estimated within each supertype by adding supertype × carrier-status terms to both models. Base models were adjusted for age at death, sex, postmortem interval and 10× method; pathology-adjusted models additionally included the square-root-transformed amyloid and tangles used in the NEBULA models. Both were fitted to the same donors with complete covariate data, in supertypes with at least 20 donors per carrier group; continuous covariates were standardized across donors, and sex was entered as a centered indicator. Carrier odds ratios (detection) and rate ratios (abundance) were corrected across supertypes using the Benjamini-Hochberg procedure, separately for each model and outcome. Attenuation was calculated as 100 × (1 - adjusted/base log ratio) for supertypes whose base-model confidence interval excluded 1. Heterogeneity across supertypes was tested with likelihood-ratio tests of supertype-specific versus common carrier effects. Models were fitted by maximum likelihood in *glmmTMB* (v1.1.15.2); all converged (optimizer status and positive-definite Hessian).

To identify the supertypes carrying the *FLT1*-pathology association, the *APOE* ε4-adjusted NEBULA main-effect models for amyloid and tangles were refitted within each supertype with at least 20 donors (monocytes excluded), with the same covariates, offset, random intercept and quality-control criteria; 10× method was dropped where only one method was present. NEBULA used the HL method for supertypes averaging fewer than 30 nuclei per donor and the LN method otherwise. The whole Microglia PVM subclass was refitted as a reference and reproduced the subclass-level estimate. Estimates were retained if the model passed quality control and *FLT1* was detected in at least 10 donors, and *P* values for *FLT1* were corrected using the Benjamini-Hochberg procedure across supertypes and both outcomes, excluding the whole-subclass reference.

### Gene regulatory network inference and regulon identification

Gene regulatory networks (GRNs) were inferred from snRNA-seq data across all 613 ROS/MAP donors with available *APOE* ε4 genotype information using pySCENIC (v0.12.1)^53^. Normalized gene expression matrices (explained in detail above) were used for this analysis. Genes expressed in at least 0.1% of cells were retained for analysis, with a minimum threshold of three expressing cells applied to subclasses containing fewer than 3,000 cells.

pySCENIC implements a three-step workflow for GRN reconstruction. First, co-expression modules between transcription factors (TFs) and candidate target genes are identified using GRNBoost2 with a curated list of human transcription factors (downloaded from https://resources.aertslab.org/cistarget/tf_lists/allTFs_hg38.txt). Second, candidate regulons are refined via RcisTarget cis-regulatory motif enrichment analysis, which retains only TF-target pairs supported by the presence of the TF’s binding motif in the target gene’s regulatory regions, thereby distinguishing direct transcriptional relationships from indirect co-expression. Motif annotations were obtained from the v10 clustered motif collection (<u>motifs-v10nr_clust-nr.hgnc-m0.001-o0.0.tbl</u>) and evaluated against both proximal (500 bp upstream and 100 bp downstream of the transcription start site, downloaded at https://resources.aertslab.org/cistarget/databases/homo_sapiens/hg38/refseq_r80/mc_v10_clu <u>st/gene_based/hg38_500bp_up_100bp_down_full_tx_v10_clust.genes_vs_motifs.rankings.feather</u>) and distal (10 kb upstream and downstream, downloaded at https://resources.aertslab.org/cistarget/databases/homo_sapiens/hg38/refseq_r80/mc_v10_clu <u>st/gene_based/hg38_500bp_up_100bp_down_full_tx_v10_clust.genes_vs_motifs.rankings.feather</u>) regulatory region databases for the hg38 genome assembly (RefSeq r80). Indirect TF-target relationships were removed using the prune2df procedure with default parameters. Third, regulon activity scores are quantified per cell using AUCell, which scores enrichment of each regulon’s target gene set within each cell’s ranked expression profile, yielding AUC scores ranging from 0 to 1.

To ensure computational tractability while preserving biological diversity, three independent random subsamples of 10,000 nuclei were generated per subclass using different seeds. Genes expressed in at least 5% of cells within each subsample were retained for network inference. Each subsample was analyzed with three independent GRNBoost2 algorithm seeds, yielding nine independent runs per subclass (three cell subsamples × three algorithm seeds). Consensus regulons were derived by retaining TF-target relationships identified in at least seven of these nine runs (78% consensus threshold); target genes were additionally required to appear in at least 50% of runs in which the corresponding TF was retained (50% gene confidence threshold). This two-level consensus procedure maximizes reproducibility while controlling for stochastic variation inherent in GRNBoost2. The number of consensus regulons identified varied across the 24 subclasses (range: 48-170; median: 80), reflecting differences in transcriptional complexity and cell yield. Consensus regulons were used to score AUC activity for all nuclei across the full cohort.

### Regulon activity analysis

(1) Differential Regulon Activity Analysis

Differential regulon activity was analyzed using various linear mixed models (LMMs). All LMM analyses were applied to the complete set of consensus regulons identified per subclass (range: 48-170 per subclass across 24 subclasses; total: 2,014 unique regulon-subclass combinations). FDR correction was applied within each subclass and model type across all regulons tested, providing a genome-wide multiple testing correction framework. Results reported in this manuscript are restricted to regulons whose target gene sets contain one or more of the ten VEGF-family genes under investigation (*VEGFA*, *VEGFB*, *VEGFC*, *VEGFD*, *PGF*, *FLT1*, *KDR*, *FLT4*, *NRP1*, and *NRP2*).

Prior to LMM fitting, cells were filtered within each subclass to retain only those with complete metadata for *APOE* ε4 status and both neuropathological indices (amylsqrt_est_8reg and tangsqrt_est_8reg). To ensure that statistical estimates were not disproportionately influenced by donors with high cell yields, donor contributions were capped at 1,000 cells per subclass; for donors exceeding this threshold, 1,000 cells were selected via random sampling. This approach improves balance of donor representation and stability of random effect estimation.

LMMs were fitted per regulon per subclass using lme4 (v1.1.38) and lmerTest (v3.2.1) in R (v4.5.1), with maximum likelihood estimation (REML = FALSE) to ensure valid comparison of fixed effects across model specifications. Donor ID was included as a random intercept in all models to account for the hierarchical structure of single-cell data. Model convergence was assessed using isSingular() and optimizer diagnostics; singular or non-converged models were excluded. Variance inflation factors (VIF) for all fixed effects were computed using the car (v3.1.5) package in R (v4.5.1); predictors with VIF > 5 were flagged for moderate-to-high multicollinearity. Within each subclass, p-values were corrected across all regulons tested using the Benjamini-Hochberg FDR procedure applied separately per model type.

- Base model:

The primary model assessed the association between *APOE* ε4 carrier status and regulon AUC score, covarying for age at death, sex, normalized PMI, normalized genes detected per cell, and sequencing method:

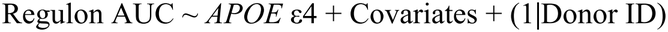

Regulons with FDR < 0.05 in the base model were considered significantly associated with *APOE* ε4 carrier status. Effect sizes are reported as the *APOE* ε4 coefficient (β), representing the mean difference in regulon AUC between carriers and non-carriers on the 0-1 AUC scale.

- Pathology-adjusted model:

To assess whether *APOE* ε4-associated regulon differences were independent of AD neuropathological burden, the base model was extended with square-root-transformed amyloid (amylsqrt_est_8reg) and tangles (tangsqrt_est_8reg) as additional fixed effects:

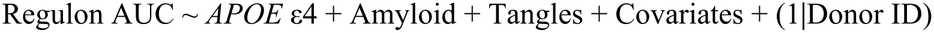

The proportion of the *APOE* ε4 effect attenuated by pathology adjustment was computed as: Attenuation = 1 - (β_path_ / β_base_), where β_base_ and β_path_ are the *APOE* ε4 fixed effect estimates from the base and pathology-adjusted models, respectively. Attenuation values near 1.0 indicate that the *APOE* ε4 -regulon association is largely explained by pathology burden; values near 0 indicate a pathology-independent direct effect. Cases where β_base_ and β_path_ had opposite signs were flagged separately, as attenuation proportions are not interpretable in this case. FDR correction was applied separately to the base and pathology-adjusted models.

1. Formal Mediation Analysis:

Mediation analyses were performed for all regulons significantly associated with *APOE* ε4 in the base model (*P*_FDR_ < 0.05); however, only findings for *PPARG*(+) in microglia PVM and *SP3*(+) in L6 IT neurons are presented in this study.

Nucleus-level AUCell scores were averaged within each donor and subclass to obtain donor-level regulon activity. Donors contributing fewer than three nuclei to a subclass were excluded, and at least 20 donors were required per regulon. Square-root-transformed amyloid and tangles were standardized to z-scores within the analyzed donors. All regression models adjusted for age at death, sex, postmortem interval, mean detected genes and, when more than one method was represented, sequencing method. Forward and reverse models of each regulon were fitted to the same donors with complete covariate data.

To quantify the extent to which the *APOE* ε4 association with regulon activity was statistically accounted for by AD neuropathology, we fitted a joint serial mediation model with amyloid specified upstream of tangles. Three ordinary least-squares models were fitted for each regulon: amyloid on *APOE* ε4 (a₁); tangles on *APOE* ε4 (a₂) and amyloid (d); and regulon activity on *APOE* ε4 (c′), amyloid (b₁) and tangles (b₂). The total association was decomposed into three indirect components— through amyloid alone (a₁b₁), amyloid acting through tangles (a₁db₂) and tangles independent of amyloid (a₂b₂), and a direct component conditional on both neuropathological measures (c′).

To examine alternative pathway orderings, we also fitted reverse-direction models with regulon activity as a potential mediator of the *APOE* ε4-pathology associations. Donor-mean regulon activity was standardized to z-scores within the analyzed donors. In two single-mediator models, regulon activity was regressed on *APOE* ε4 (a), and either amyloid or tangles was regressed on *APOE* ε4 (c′) and regulon activity (b), yielding an indirect component through regulon activity (ab). An additional serial mediation model specified amyloid upstream of regulon activity, with tangles as the outcome. The three regressions modeled amyloid on *APOE* ε4 (a₁); regulon activity on *APOE* ε4 (a₂) and amyloid (d); and tangles on *APOE* ε4 (c′), amyloid (b₁), and regulon activity (b₂). This decomposed the total association into indirect components through amyloid alone (a₁b₁), amyloid acting through regulon activity (a₁db₂), and regulon activity independently of amyloid (a₂b₂), together with the direct component (c′).

Because all equations within each model used the same donors and covariates, the direct and total indirect components summed to the total *APOE* ε4 association estimated without mediators; this identity was verified for each regulon and model. Each component was also expressed as a proportion of the total association. For reverse-direction models, proportions were reported only when the 95% confidence interval of the total association excluded zero. Confidence intervals were estimated using the percentile method from 2,000 donor-level bootstrap resamples, retaining variables on the scales defined for the analyzed sample. Two-sided *P* values were calculated as twice the smaller proportion of bootstrap estimates above or below zero, with a minimum reported value of 1/(B + 1), where B = 2,000. Benjamini–Hochberg correction was performed within each subclass, separately for each model and effect, across all eligible *APOE* ε4-associated regulons rather than only those reported here. For reverse-model indirect pathways, joint-significance *P* values were additionally calculated as the largest bootstrap *P* value among the component coefficients, with FDR correction pooled across regulons. Analyses were performed in R (v4.6.0). Because these analyses used cross-sectional observational data, the specified pathway orderings represent statistical decompositions and do not establish causal mediation.

1. Low-pathology Analysis:

To distinguish direct cell-autonomous *APOE* ε4 effects from those driven by the correlation between *APOE* ε4 genotype and pathology accumulation, the base model was refitted in donors with jointly low neuropathological burden. Low-pathology donors were defined by a joint bottom-tertile criterion: square-root-transformed amyloid and tangles both at or below the 33rd percentile of the cohort distribution. Quantile thresholds were computed from donor-level values (one observation per donor, independent of cell yield) to prevent high-cell-yield donors from disproportionately influencing threshold determination. The low-pathology subsets comprised 89-124 donors per subclass, including 12-14 *APOE* ε4 carriers, and were therefore used to compare effect sizes with the full-cohort estimates rather than to test individual regulons. This joint criterion ensures low burden on both pathology axes simultaneously. Cell subclasses with fewer than 20 total low-pathology donors or fewer than five low-pathology *APOE* ε4 carriers were excluded; 23 of 24 subclasses met inclusion criteria:

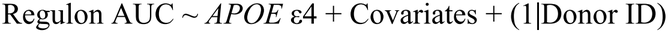

1. *APOE* ε4 × Pathology Interaction Models:

To distinguish pathology confounding from genuine effect modification, interaction models were fitted separately for amyloid and tangles. Both pathology scores were standardized to z-scores within each subclass prior to fitting, using scaling parameters computed across all donors before any cell filtering, ensuring that interaction coefficients are directly interpretable as the change in *APOE* ε4 effect per one standard deviation increase in pathology burden and that amyloid and tangle coefficients are directly comparable in magnitude. The amyloid interaction model was:

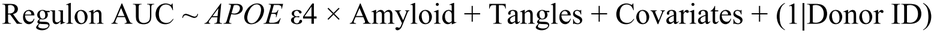

The tangle interaction model was:

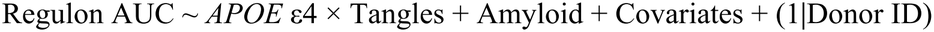

The *APOE* ε4 main effect in each interaction model is interpreted at the mean pathology level (z-score = 0). A significant positive interaction indicates that the *APOE* ε4 effect scales with pathology severity, consistent with effect modification, whereas a null interaction is consistent with confounding. FDR correction was applied separately within each subclass.

1. *APOE* ε4-stratified Pathology Association Models:

To characterize whether pathology-regulon relationships differ between *APOE* ε4 carriers and non-carriers, regulon activity models were fitted separately within each genotype group. The stratified model was:

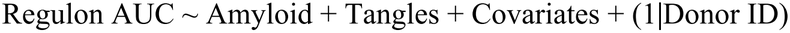

Both amyloid and tangles were included simultaneously to account for their mutual correlation. VIF was computed once per stratum per subclass using a random outcome vector; predictors with VIF > 5 were flagged. FDR correction was applied separately to amyloid and tangle terms within each stratum and subclass. Regulons were classified as carrier-specific (P_FDR_ < 0.05 in carriers only), non-carrier-specific (P_FDR_ < 0.05 in non-carriers only), concordant (significant in both strata, same direction), or discordant (significant in both strata, opposite direction).

1. Sex Interaction and Sex-Stratified Models:

To evaluate whether ε4-associated regulon activity differs by biological sex, an interaction model was fitted:

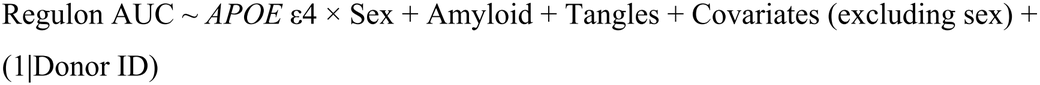

Amyloid and tangles were retained as covariates given their correlation with *APOE* ε4. Sex-stratified models were additionally fitted separately in female and male donors with *APOE* ε4 retained as a fixed effect alongside pathology measures, as *APOE* ε4 carrier rates differ between sexes in this cohort:

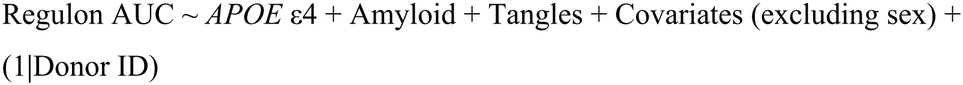

All 24 subclasses met the minimum threshold of 10 donors per sex group. FDR correction was applied independently to the interaction term and to each sex-stratified *APOE* ε4coefficient within each subclass.

### Multiple test correction

Statistical analyses were conducted in RStudio (R v4.5.1). Significance was set a priori to α=0.05. For each independent negative binomial mixed model (Nebula), multiple testing correction was applied using the Benjamini-Hochberg False Discovery Rate (FDR) method, jointly across all gene-subclass-outcome combinations (10 genes × 25 subclasses × 5 outcomes). For the regulon activity linear mixed model analysis, FDR correction was applied cross all regulons within each transcriptomic subclass separately using the Benjamini-Hochberg procedure. Only regulons from models that met convergence and non-singularity criteria were included in FDR correction.

## Data availability

Raw sequence and processed data of snRNA-seq from SEA-AD IAC study are available at Synapse (https://www.synapse.org/#!Synapse:syn31512863). All other data generated or analyzed in this study are included in the article and its Supplementary Information. All codes used for analysis discussed in the manuscript are available upon request.

## Consent statement

All ROS/MAP participants signed an informed repository consent and an Anatomic Gift Act. Informed consent for SEA-AD research brain donation was obtained according to protocols approved by the UW and Kaiser Permanente Washington Health Research Institute IRBs. Secondary analyses of the above datasets were approved by the Vanderbilt University Medical Center IRB.

## Acknowledgements

The authors thank all participants and their families from each of the studies we mentioned for their generous donation and support for research. The results published here are in whole or in part based on data obtained from the AD Knowledge Portal (https://adknowledgeportal.org).

## Contributions

Y.W. and T.J.H. designed the project. Y.W. conducted all the analysis and analyzed the results. Y.W. and T.J.H. wrote the manuscript. K.J.T. and L.D. contributed to data analysis, interpretation, and critical revision. P.L.D. and V.M. contributed to data generation, data analysis, funding, and critical revision. C.C.K., M.G., C.D.K., J.A.S., and D.A.B. contributed to data generation, funding, and critical revision. All authors read and approved the final manuscript.

## Supplementary information

**Supplementary Fig. 1.**
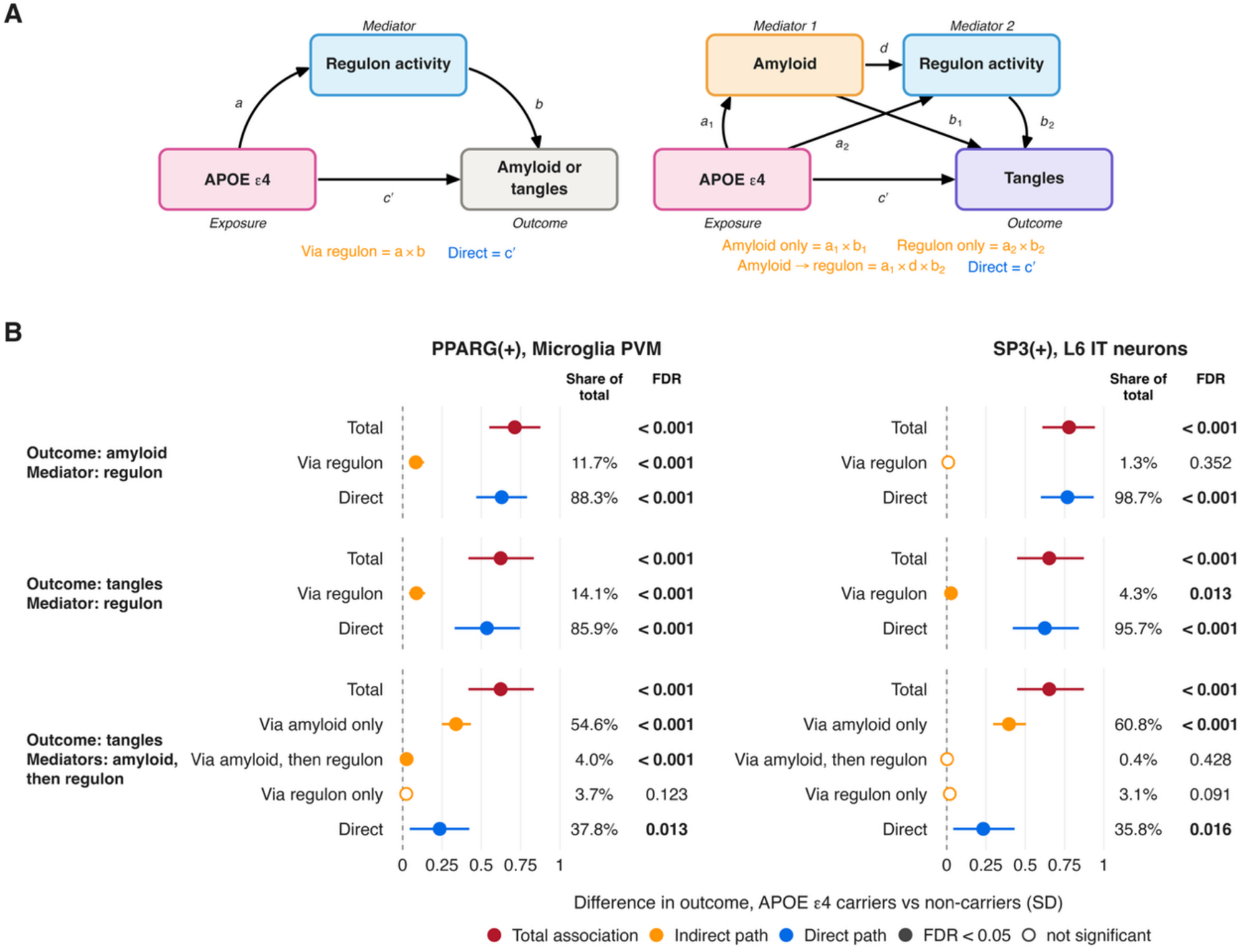
Reverse-direction mediation: regulon activity as a mediator between *APOE* ε4 and AD neuropathology. **(A)** Schematics of the reverse-direction models. Left, single-mediator models in which donor-level regulon activity mediates the association between *APOE* ε4 carrier status (exposure) and amyloid or tangles (outcome; fitted separately for each outcome): the indirect path through the regulon is a × b and the direct path c′. Right, serial model for tangle density with amyloid upstream of regulon activity: indirect paths through amyloid only (a₁ × b₁), through the regulon only (a₂ × b₂) and through amyloid then the regulon (a₁ × d × b₂), and the direct path c′. Arrows represent specified statistical pathways rather than established causal relationships. **(B)** Reverse-direction mediation for *PPARG*(+) in Microglia PVM (left) and *SP3*(+) in L6 IT neurons (right). For each model (rows, labelled on the left), points show the part of the difference in the outcome between *APOE* ε4 carriers and non-carriers carried by each path, in standard-deviation units (amyloid and tangles were z-scored across donors), and horizontal lines 95% confidence intervals from 2,000 donor bootstrap resamples. Total association, red; indirect paths, orange; direct path, blue. Share of total is the proportion of the total association carried by each path. Filled symbols and bold values indicate *P*_FDR_ < 0.05; FDR, Benjamini–Hochberg correction.

**Supplementary Fig. 2.**
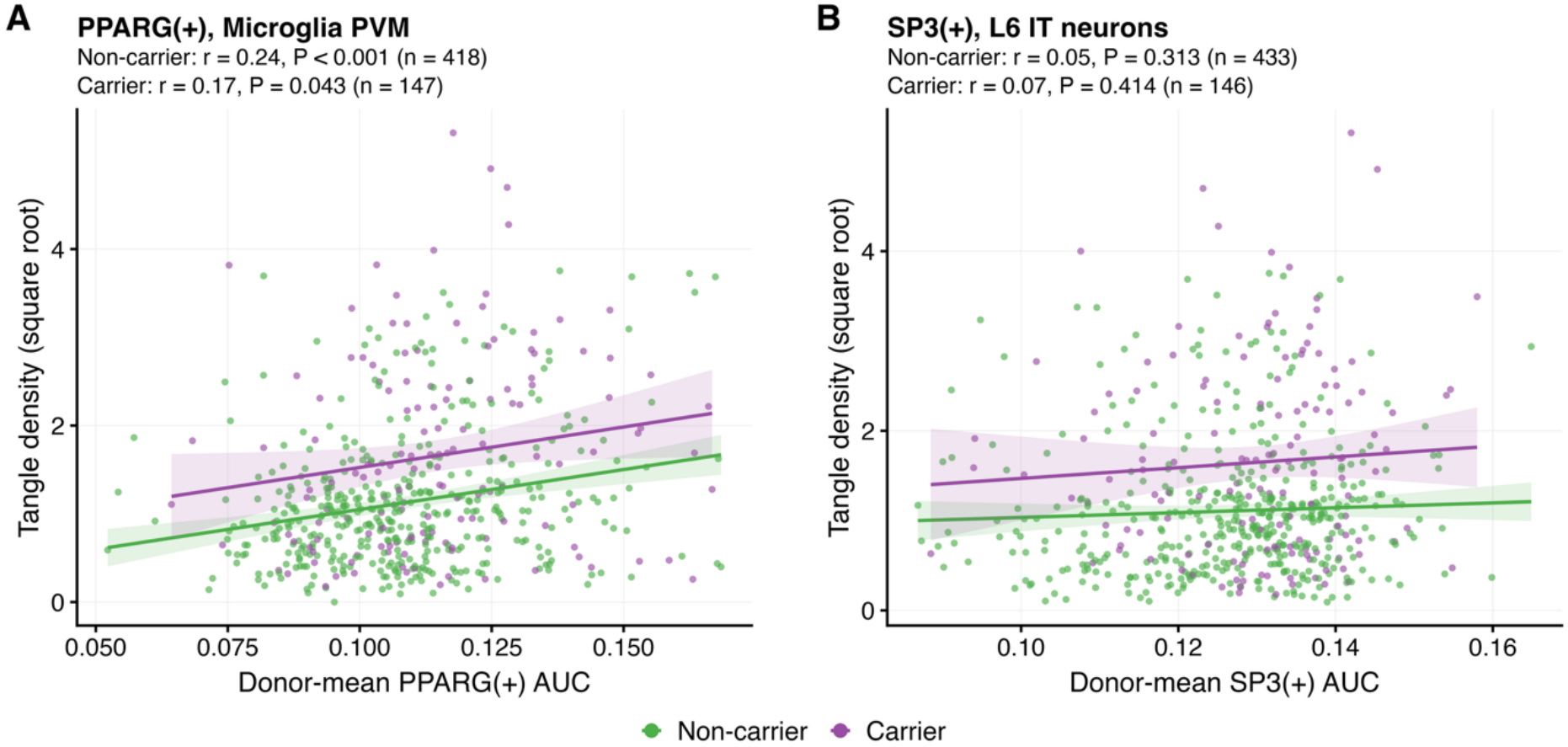
Donor-level regulon activity and tangle density in *APOE* ε4 carriers and non-carriers. (A, **B)** Donor-mean *PPARG*(+) regulon activity (AUC) in Microglia PVM (A) and *SP3*(+) regulon activity in L6 IT neurons (B) plotted against tangle density (square-root scale) for *APOE* ε4 non-carriers (green) and carriers (purple). Each point is one donor. Lines show least-squares fits with 95% confidence bands for each group; Pearson correlation coefficients (r), two-sided *P* values and donor numbers for each group are given above each panel. These associations are unadjusted and descriptive, without correction for multiple testing.

